# Development of *Mycobacterium tuberculosis* cryopreservation protocols for phage-based diagnostics

**DOI:** 10.64898/2026.12.01.770622

**Authors:** Maeve L. Woodhouse, Pranabashis Haldar, Galina V. Mukamolova

**Author notes:** Corresponding author: Galina Mukamolova.

## Abstract

**Introduction:** Tuberculosis (TB), caused by *Mycobacterium tuberculosis* (Mtb), is a major infectious disease with significant diagnostic challenges. Phage-based assays such as Actiphage use D29 mycobacteriophage to infect viable mycobacteria, releasing DNA for polymerase-chain reaction (PCR)-based detection. Actiphage can detect viable mycobacteria in blood samples from TB patients.

**Gap statement:** Actiphage currently requires fresh samples, and a compatible cryopreservation method has been established.

**Aim:** To develop a cryopreservation method enabling Actiphage detection of Mtb in stored samples.

**Methodology:** Mycobacteria detection by colony-forming unit (CFU) counting and by Actiphage-PCR was compared before and after cryopreservation under different conditions. *Mycobacterium bovis* Bacille Calmette-Guérin (BCG), Mtb cultures, and Mtb-infected THP-1 cells as a model for TB patient peripheral blood mononuclear cells, were evaluated.

**Results:** A reliable BCG control was established to assess Actiphage performance and reproducibility. Cryopreservation protocols were developed for cultured Mtb and Mtb-infected THP-1 cells. Both 10% (v/v) glycerol or 10% (v/v) DMSO preserved Mtb at −80°C without requiring additional post-thaw resuscitation. The protocol was effective for Mtb but not BCG.

**Conclusion:** Mtb samples can be cryopreserved at −80°C with 10% (v/v) glycerol for subsequent detection by phage-based assays, enabling Actiphage testing of stored samples.

## Introduction

Tuberculosis (TB) affects over 8 million people and claims over 1 million lives annually [1]. Timely diagnosis is crucial for effective TB control and treatment. Recent advances in TB diagnosis, including blood-based assays and the development of biomarkers [2, 3], enable more efficient detection of *Mycobacterium tuberculosis* (Mtb), the causative agent of tuberculosis. However, many of these assays cannot distinguish between viable and dead Mtb or latent TB infection or active disease.

Bacteriophage-based assays exploit the ability of bacteriophages to infect viable bacteria. The Actiphage assay uses bacteriophage D29 to lyse mycobacteria, releasing DNA for detection by PCR. An additional filtration step following phage-mediated lysis removes unlysed cells or cellular debris, reducing contamination with non-phage released DNA.

D29 bacteriophage is a tailed bacteriophage that can infect a broad range of mycobacteria, including Mtb, *Mycobacterium bovis* BCG (BCG), *Mycobacterium avium* subsp. *paratuberculosis* (MAP), *Mycobacterium ulcerans, Mycobacterium smegmatis* [4–6].

Actiphage has been used to detect Mtb in blood samples from TB patients [6, 7], *Mycobacterium bovis* in blood from cattle with bovine TB [8], and *Mycobacterium avium* subsp. *paratuberculosis* (MAP) in milk samples [9] and in blood from cattle and deer with Johne’s disease [10, 11]. The assay involved isolation of peripheral blood mononuclear cells (PBMC) where Mtb normally resides. The Actiphage assay is currently performed using fresh blood samples [6, 10].

Establishing whether this can be reliably applied to stored samples would increase its accessibility and facilitate wider use. To achieve this, a suitable method of cryopreserving blood samples while maintaining mycobacterial viability and susceptibility to D29 infection is required.

Freezing and thawing can cause irreversible damage to cellular components through multiple stresses. Formation of intracellular ice crystals, cellular dehydration, increased solute concentration during freezing can lead to cell shrinkage, membrane rupture an ultimately cell death as reviewed by [12]. Current approaches to minimise such damage include optimising cooling rates and using cryoprotective agents (CPA) [13]. CPAs can also minimise the loss of intracellular water by osmosis during freezing, as it is energetically less favourable for water bound to solutes, for example through hydrogen bonding, to leave the cell or form intracellular ice crystals [14, 15]. Widely used CPAs include dimethyl sulfoxide (DMSO) and glycerol.

DMSO is an amphipathic solvent containing a highly polar sulphinyl group and two apolar methyl groups which enables it to interact with both polar and nonpolar molecules and cross hydrophobic barriers such as the plasma membrane [16]. These properties make DMSO suitable for cryoprotection PBMCs and eukaryotic cell lines. Cell recovery could be further improved by adding foetal bovine serum (FBS) [17] or by optimising warming and cooling rates [18–20]. The human monocytic leukaemia cell line THP-1, originally established in 1980 [21], has been maintained in the American Type Culture Collection repository using 10% (v/v) FBS and 5% (v/v) DMSO, making this cell line a valuable resource for scientific research.

Glycerol, another common CPA, is widely used for the cryoprotection of bacterial stocks, including mycobacteria [22-24]. In aqueous glycerol, hydrogen bonds form predominantly between water hydrogen atoms as donors and glycerol oxygen atom as acceptors. As the glycerol concentration increases, hydrogen bonding between solute and water molecules become more prevalent. Solution density also increases with increasing molality or decreasing temperature [14].

Exposure to low temperatures slows metabolic processes and may induce a physiological state resembling dormancy [25], a well-established feature of mycobacteria (reviewed, for example, by [26]). Previous studies have shown that storage of clinical TB samples in 10% (v/v) glycerol preserves Mtb phenotypes, while incubation in liquid medium restores active growth [24]. As D29 preferentially infects metabolically active mycobacteria [5], an additional resuscitation step may therefore be required before phage-based detection of cryopreserved samples.

The aim of this study was to establish an effective cryopreservation method compatible with the Actiphage assay, initially using BCG and Mtb cultures and subsequently Mtb-infected macrophages. The requirement for a post-thaw recovery was also investigated.

## Methods

### Cultivation of mycobacteria

*Mycobacterium bovis* BCG Glaxo (BCG) and *Mycobacterium tuberculosis* H37Rv were obtained from GSK Plc and Professor W.R. Jacobs (Albert Einstein College of Medicine), respectively. These were grown in liquid Middlebrook 7H9 media (Becton, Dickinson and Company Ltd), supplemented with 10% (v/v) albumin glucose complex (ADC), 0.2% (v/v) glycerol and 0.05% (w/v) Tween 80 (thereafter, designated as s7H9) at 37°C statically or with shaking at 100 rpm. Actiphage medium plus (PBD Biotech), was used for the Actiphage phage assay. Colony-forming unit (CFU) counting was done on Middlebrook 7H10 agar (Becton, Dickinson and Company Ltd), supplemented with 0.5% (v/v) glycerol and 10% (v/v) ADC. Mycobacteria were serially diluted and 4×10 μl drops from each dilution were spotted on agar and after drying plates were sealed and incubated statically 37°C for up to 6 weeks.

### BCG control preparation

BCG was grown frozen stock in s7H9 to an optical density at 580nm (OD_580_) of 0.5-0.9, subcultured into fresh s7H9 and grown at 37°C up to OD_580_ 0.3-0.6. This was centrifuged at 10,000xg for 10 minutes and washed twice in sterile 10% (v/v) glycerol. The pellet was resuspended in Actiphage media plus (media plus) and diluted to OD_580_ 0.001. This diluted culture (20μl) was added to 20ml of media plus and incubated at 37°C statically for up to 14 days. The culture was sampled every day for CFU counting and phage assay. For subsequent experiments 7–9-day old BCG culture was used as positive control.

### THP-1 infection

THP-1 human cell line (ATCC® TIB-202™) was grown in Roswell Park Memorial Institute (RPMI) media containing L-glutamine and sodium bicarbonate (Merck) supplemented with 10% (v/v) foetal bovine serum (FBS) (Merck) and incubated at 37°C with 5% CO_2._

THP-1 stocks were defrosted at 37°C and grown in prewarmed supplemented RPMI for 1 week, with medium replaced every 2-3 days. Cells were diluted in fresh medium to 2×10^5^ cells ml^−1^ and phorbol 12-myristate 13-acetate (PMA) was added at 100 ng ml^−1^ to differentiate THP-1 into adhering macrophages. Cells were incubated for 24 h before media was removed and fresh supplemented RPMI was added and incubated for another 24 h before use.

Mtb was added to the wells at an MOI of 1 and incubated for 3 hours to allow infection before the addition of 200 μg ml^−1^ amikacin to kill extracellular bacteria. After 1 h, media was removed from wells and cells were washed twice in prewarmed phosphate buffered saline (PBS) (Gibco). New media was added. At this point, day 0 CFU counts were done. The cell culture plate was incubated until harvesting at day 5.

To harvest cells, wells were scraped gently with a pipette tip. Cell suspension was transferred into microfuge tubes and centrifuged at 10,000 x g for 10 min. The pellet was resuspended in sterile water and incubated at room temperature for 20 minutes to allow cell lysis. Cell suspension was centrifuged at 10,000 x g for 10 min and resuspended in media plus for phage assay and CFU counts. If cells were being frozen, then instead of resuspension in water, cells were resuspended in either 10% (v/v) glycerol or FBS + 10% (v/v) DMSO.

### Phage assay

For mycobacterial cultures grown in media with Tween 80 were centrifuged at 10, 000 x g for 10 min and washed twice in 10% (v/v) glycerol before resuspension in media plus.

The phage assay was done using the Actiphage assay kit (PBD Biotech) according to the manufacturer’s instructions. Freeze dried D29 was made up in 230 μl media plus and 10 μl was added to phage positive samples. For phage negative samples, media plus was used in place of phage suspension. Samples were incubated at 37°C for 3.5 h before filtration through rapid tube columns (PBD Biotech) by centrifugation at 13, 000 x g for 3 minutes.

For Mtb samples, a second filtration through a 0.2 μm filter column (Costar Spin-X) was done, by transferring liquid into a new column and centrifuging again at 13,000 x g for 3 minutes.

DNA concentration and purification was done using the Monarch PCR & DNA Cleanup Kit (New England Biolabs) and phage lysate samples were frozen at −20°C until use.

### Cryopreservation protocol

Bacterial cultures or infected macrophages were resuspended in either 10% (v/v) glycerol or FBS + 10% (v/v) DMSO as a CPA. For fast freezing method, samples were frozen directly at −80°C and for the slow freezing method, freezing was slowed using a Mr Frosty container at −80°C overnight before long-term storage at −150°C.

Samples were defrosted at room temperature and resuspended in medium plus. For resuscitation experiments, samples were incubated at 37°C for 0-7 h and 16 h before addition of phage and CFU counting. The cryopreservation and phage assay process is shown in Fig. 1.

**Fig. 1.**
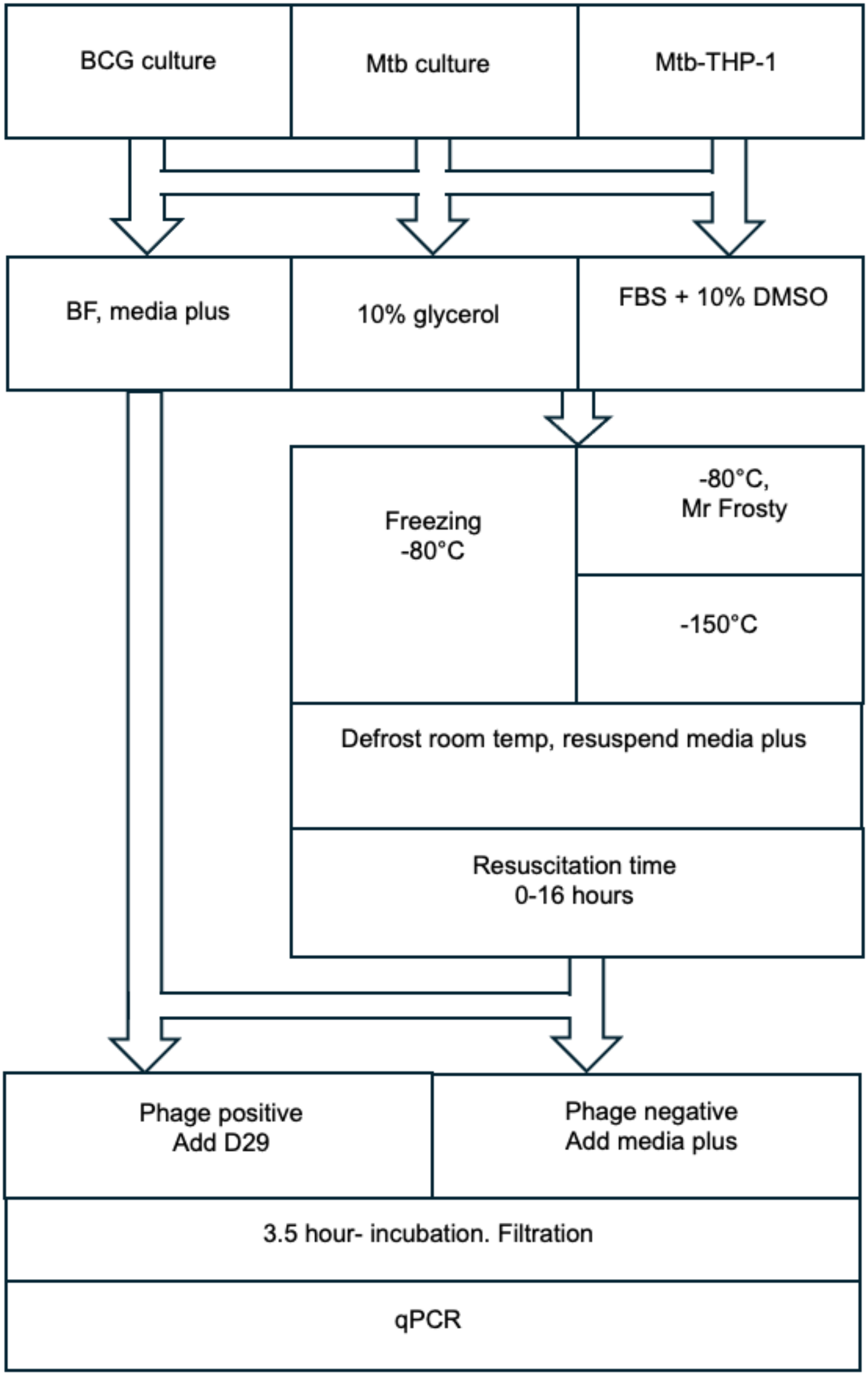
Schematic overview of the cryopreservation experiments performed.

### PCR detection

A Rotor-Gene Q real-time PCR instrument (Qiagen) with Rotor-Gene Q series software was used for amplification and data analysis. Reactions were performed in 0.1 ml strip tubes and caps (Qiagen). For SYBR Green assays, the Absolute qPCR SYBR Green mix (Thermo Scientific) was prepared according to the manufacturer’s instructions. A previously developed protocol targeting IS6110 was used [27]. The Primers were 5’-TCAAGGAGCACATCAGCC-3’ (forward) and 5’-TCACGGTTCAGGGTTAGC-3’ (reverse). PCR cycling conditions were 95°C for 5 min, followed by 45 cycles at 95°C for 10 s, 58°C for 10 s and 72°C for 4 s with fluorescence acquisition 72°C. This was followed by a melting curve at 95°C for 5 s and 65°C for 1 min, followed by heating to 97°C at a rate of 5°C/s.

Each run included a no template control (NTC) containing UltraPure DNAse and RNAse free water (Invitrogen), a phage control (PC) containing phage suspension and a phage-positive and phage-negative BCG controls. Results were converted to copies ml^-1^, and the mean NTC value was subtracted from the corresponding sample values. The Bio-T kit MTBC Taqman PCR assay (Biosellal) was performed according to the manufacturer’s instructions.

### Statistical Analysis

At least three independent biological replicates were included in each experiment, and all experiments were performed at least twice. Statistical significance was assessed by ANOVA and two-tailed Student’s *t*-test. All analyses were performed using GraphPad Prism 11.

## Results and Discussion

### Actively growing BCG cultures provide as robust positive control

A method was first developed to produce a reliable BCG positive control for detecting phage-mediate DNA release by comparing phage-treated samples and untreated samples. Because detergents interfere with phage infection [28], BCG must be cultured without Tween 80. However, under these conditions BCG forms pellicle-like biofilms and releases substantial extracellular DNA (eDNA) [29], increasing background DNA and making phage-mediated lysis challenging to detect. In addition, the growth phase of detergent-free BCG is difficult to determine.

To establish a reproducible positive control, BCG cultures were washed, diluted to approximately 100 CFU ml-^1^ in Tween 80-free medium and incubated for up to 10 days before analysis by the phage assay and CFU enumeration. DNA concentrations increased progressively in phage-positive samples but remained relatively unchanged in phage-negative controls (Fig. 2). The difference between the two groups increased from day 6 to 9, indicating more readily detectable D29-mediated lysis. This is consistent with previous evidence that D29 preferentially infects actively growing mycobacteria [5].

**Fig. 2.**
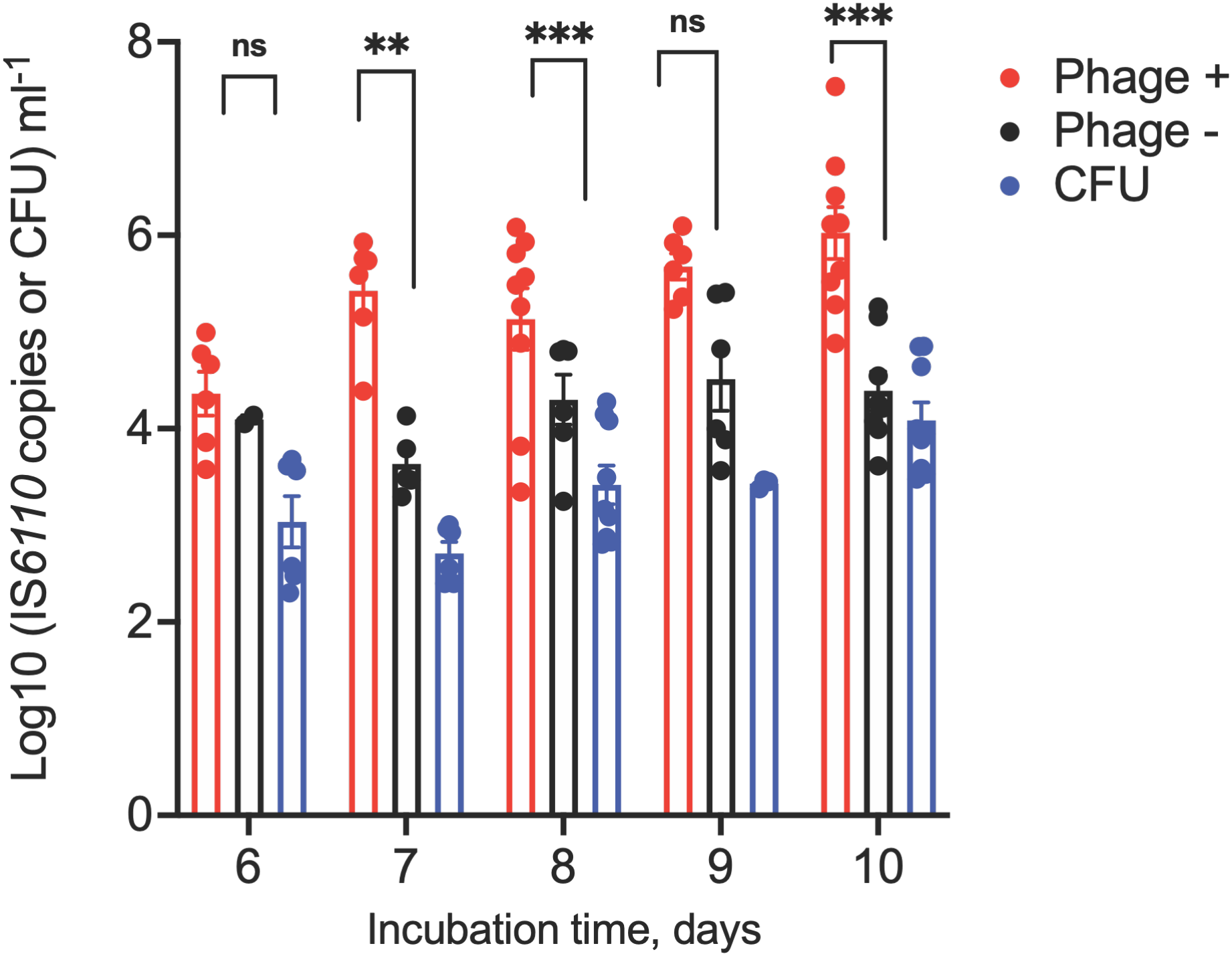
Comparison of DNA concentrations and CFU counts in growing BCG cultures. BCG cultures were prepared as described in the Methods. DNA concentrations and CFU counts are expressed as log10 IS6110 copies ml^-1^ or log10 CFU ml^-1^, respectively. Data shown as mean ± SEM from three independent experiments (n=6).

CFU counts increased by approximately one order of magnitude between days 6 and 10, supporting active bacterial growth. However, qPCR estimates were up to 3 log higher than CFU counts. As the qPCR target IS6110 is present as a single copy in BCG [30], this discrepancy likely reflects underestimation by CFU enumeration, particularly because mycobacterial clumping is enhanced in the absence of Tween 80.

Overall, these results identify days 7–9 as the optimal window for using BCG as a positive control, when phage-mediated DNA release is clearly distinguishable from background DNA in phage-negative samples.

### Mtb, but not BCG, can be efficiently cryopreserved for the Actiphage assay

Freezing reduced BCG viability under all conditions (Fig. 3A), with CFU counts decreasing by nearly 2 log_10_ in glycerol, from 9 × 10^4^ to 1 × 10^3^ CFU ml^−1^, but only modestly in DMSO/FBS. Freezing rate had little effect. Actiphage detection was not significantly different between phage-positive and phage-negative samples, while increased DNA in phage-negative glycerol samples suggested freeze-induced cell damage. Post-thaw resuscitation did not affect CFU counts, but after 6 h increased DNA detection in phage-positive samples, producing a significant difference from phage-negative controls (p<0.01, t-test, Fig. 3B). Thus, cryopreserved BCG is unsuitable for direct Actiphage analysis, although post-thaw resuscitation improves detection.

**Fig. 3.**
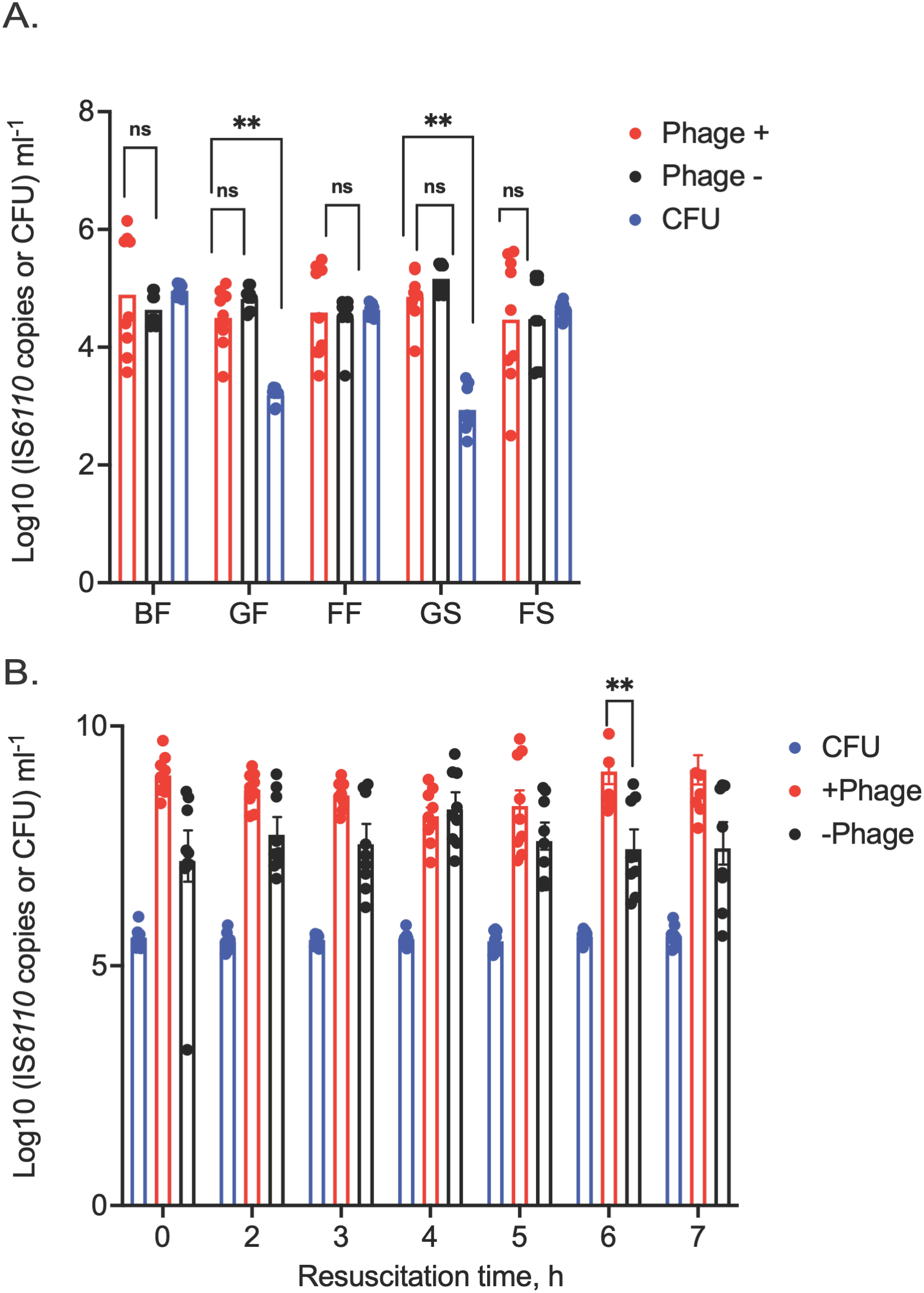
Effect of cryopreservation and resuscitation conditions on BCG detection by CFU enumeration and phage assay. BCG cultures were cryopreserved in 10% glycerol (GLY) or FBS containing 10% DMSO (FBS) by fast (−80°C) or slow freezing (Mr Frosty, followed by −150°C) for 2 months (A). After thawing, samples were incubated in media plus at 37°C for 5 h (A) or 0–7 h (B); samples in (B) were frozen in 10% glycerol at −80°C. BCG was quantified by CFU enumeration or phage assay followed by *IS6110* qPCR. Data are mean ± SEM (n = 9).

In contrast, freezing reduced Mtb CFU counts by only 0.5 log_10_ in glycerol and 0.3 log_10_ in DMSO/FBS (Fig. 4A). Phage-positive samples contained nearly 2 log_10_ more DNA than phage-negative controls with both cryoprotectants before and after freezing, demonstrating robust Actiphage detection following cryopreservation. Additional resuscitation for up to 5 h did not improve CFU counts or phage detection, with the difference between phage-positive and phage-negative samples remaining approximately 1.5 log_10_ (Fig. 4B).

**Fig. 4.**
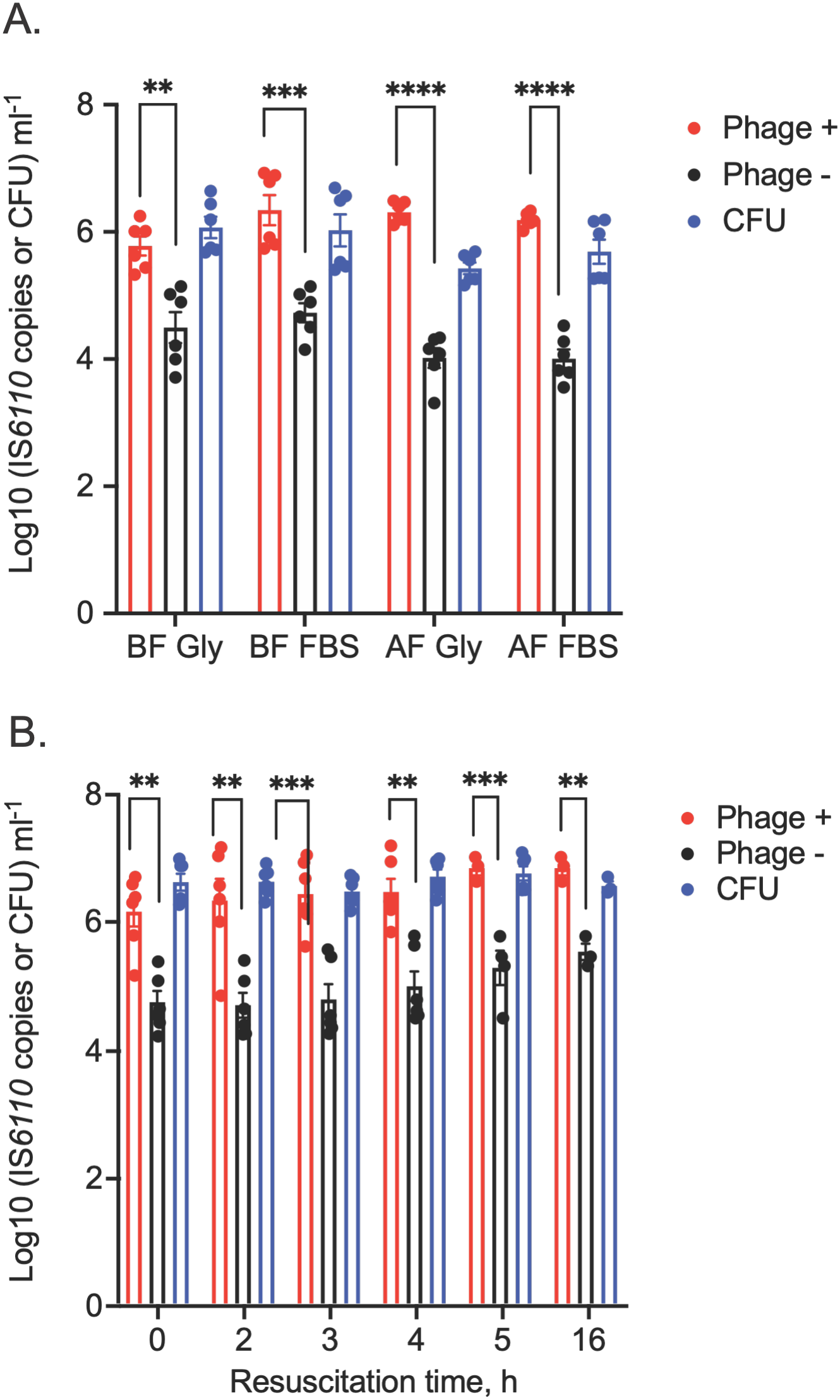
Effect of cryoprotective agents and resuscitation time on Mtb detection by Actiphage assay and CFU enumeration. A. Mtb cultures prepared as described in Methods and resuspended in 10% (v/v) glycerol (GLY) or FBS containing 10% (v/v) DMSO (FBS) for freezing and storage at −80°C); before-freezing (BF) samples. Bacterial concentrations were determined by CFU enumeration and phage assay followed by SYBR Green qPCR targeting *IS6110* and expressed as log10IS6110 copies ml^−1^. after subtraction of the mean NTC value. Data shown as mean ± SEM (n = 9) from three biological samples done in technical replicates.

Collectively, these results demonstrate that Mtb can be efficiently cryopreserved in either glycerol or DMSO/FBS for direct Actiphage analysis, whereas BCG requires post-thaw resuscitation for reliable detection. BCG is an attenuated derivative of *M. bovis* with multiple genomic deletions [31] that affect its physiology and virulence. These genetic differences may contribute to the greater sensitivity of BCG to stresses associated with freezing observed here.

### Mtb-infected THP-1 cells provide a robust control for Actiphage-compatible cryopreservation

Freezing had no significant effect on Mtb viability in infected THP-1 cells, with CFU counts remaining at approximately 10^6^ CFU ml^−1^ with either cryoprotectant (Fig. 5A). Phage-positive samples contained significantly more DNA than phage-negative controls (*P* < 0.001), with approximately 10^6^ versus 10^4^ IS6110 copies ml^−1^, respectively. DNA detection decreased slightly after freezing but was comparable between glycerol and DMSO/FBS. Thus, both cryoprotectants preserved Mtb sufficiently for subsequent Actiphage detection.

**Fig. 5.**
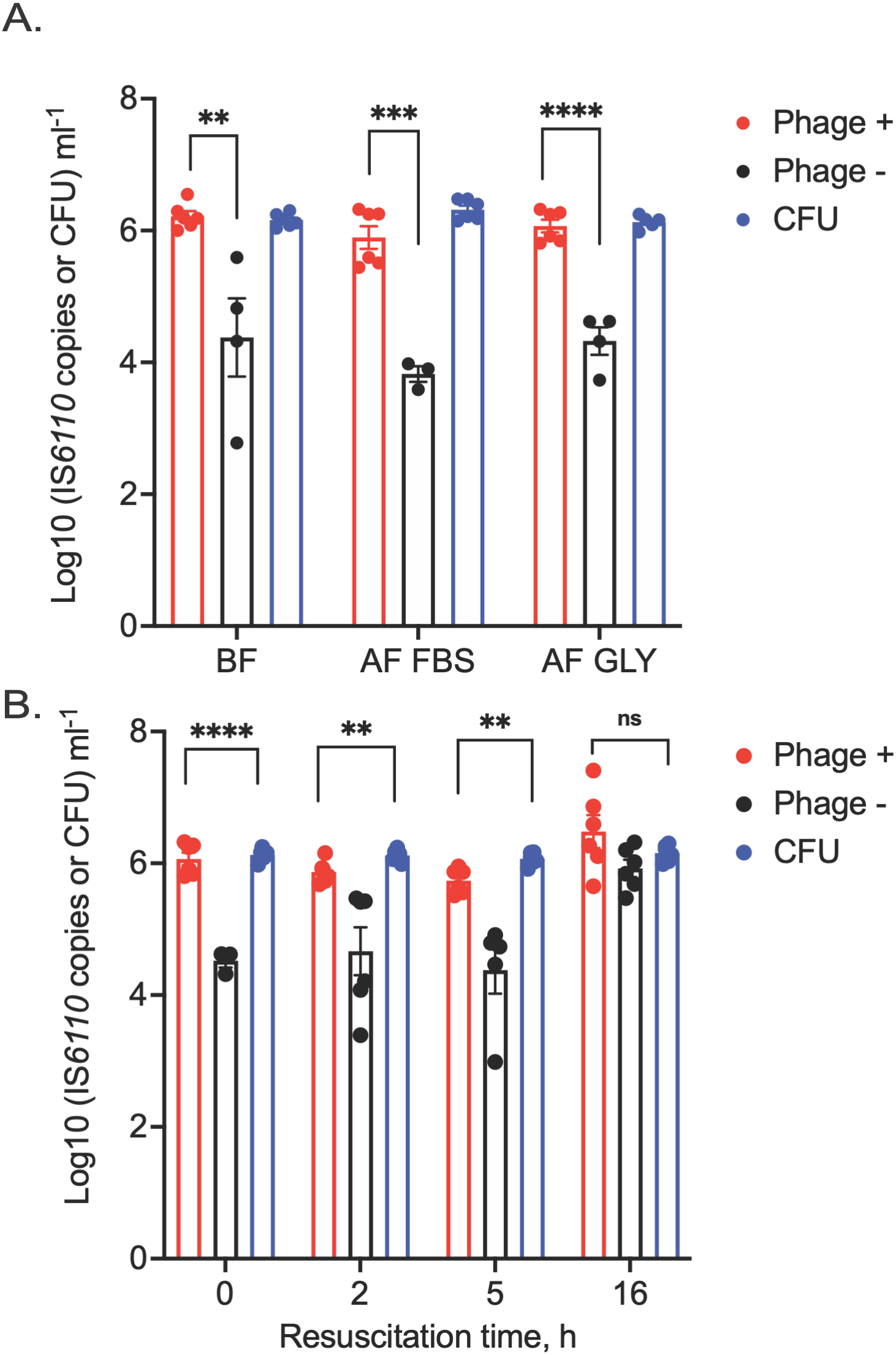
Effect of cryoprotective agents and resuscitation time on Mtb recovered from infected macrophages. THP-1 cells were infected as described in the Methods and harvested 5 days post-infection. Following lysis, Mtb was analysed before freezing (BF) or cryopreserved at −80°C in 10% (v/v) glycerol (GLY) or FBS containing 10% (v/v) DMSO (FBS) (A). For resuscitation experiments (B), samples frozen in 10% glycerol were thawed, washed, resuspended in media plus, and incubated at 37°C for 0–16 h. Mtb concentrations were determined by CFU enumeration or phage assay followed by *IS6110* qPCR. Phage assay results are expressed as log10 *IS6110* copies ml^−1^ after subtraction of the mean NTC value. Data are mean ± SEM from two independent experiments performed in triplicate (n = 6).

Post-thaw resuscitation was not required (Fig. 5B). Phage-positive samples showed approximately 2 log_10_ higher DNA levels than phage-negative controls after 0, 2 and 5 h of resuscitation, whereas this difference was lost after 16 h due to increased background DNA. CFU counts remained at approximately 10^6^ CFU ml^−1^ throughout, indicating no detectable bacterial replication during resuscitation.

Overall, Mtb-infected THP-1 samples can be cryopreserved in either glycerol or DMSO/FBS and analysed by Actiphage immediately after thawing, without additional resuscitation. As macrophage cell lines are widely used to model Mtb infection and generate persister populations [32], cryopreservation provides a useful approach for preserving Mtb in the distinct physiological states that arise during intracellular infection.

### Actiphage Bio-T MTBC PCR detects Mtb at 33–192 CFU per sample

Nucleic acid amplification tests are increasingly used for Mtb detection in clinical samples, including blood [33], [3]. The GeneXpert Mtb/RIF Ultra assay (Cepheid), which targets *rpoB*, IS*6110* and IS*1081* [34], is widely used for molecular diagnosis of pulmonary TB [35]. Pilot data assessing low concentration Mtb phage lysates using the Taqman Bio-T MTBC kit (Biosellal) suggest a LOD of between 33 and 192 CFU per sample. This is comparable to published LODs using GeneXpert, which vary considerably. Studies using Mtb-spiked sputum reported LODs of 131 CFU/ml [36], 786 CFU/ml [37], and 2.13 × 10^3^ CFU/ml [38].

As mycobacterial clumping may cause CFU enumeration to underestimate bacterial numbers, CFU-based LOD estimates should be interpreted cautiously. Further validation of the cryopreservation methods developed here using blood samples from TB patients is required to establish their suitability for phage-based analysis of cryopreserved clinical samples.

## Acknowledgements

We are grateful to Professor W.R. Jacobs (Albert Einstein College of Medicine) for providing the *Mycobacterium tuberculosis* H37Rv strain. We acknowledge the Centre for Core Biotechnology Services at the University of Leicester for provision of the containment level 3 laboratory. We thank Ben Swift and Catherine Rees for useful discussions. We also thank Hemu Patel at the Department of Clinical Microbiology, University Hospitals of Leicester NHS Trust for help with preliminary data. MW was funded by the University of Leicester LeMiD studentship.

## Author Contributions

Conceptualization: GVM, PH; Data collection: MW, Data analysis and interpretation: MW, GVM; Writing – original draft: MW and GVM.

